# Tandem gene architecture enables recurrent dosage adaptation during adaptive laboratory evolution

**DOI:** 10.64898/2026.12.06.771790

**Authors:** Ping-Hung Hsieh, Stephan Lane, Jingxia Lu, Aurosish Sharma, Huimin Zhao, Yasuo Yoshikuni

## Abstract

How genome architecture shapes the accessibility and repeatability of adaptive variation remains poorly understood, particularly in clonally propagating diploid microorganisms. We previously proposed the genomic equalizer model, in which tandem paralogs provide heritable dosage states accessible to selection. Here, we experimentally tested this model through time-resolved adaptive laboratory evolution of *Pichia kudriavzevii* under increasing citramalate stress. Despite extensive lineage-specific loss of heterozygosity and aneuploidy, three independent populations converged on increased dosage of the gene1192/gene1193 tandem locus. Long-read sequencing revealed tandem-array expansion accompanied by chimeric repeat units generated through paralog sequence remodeling, while other loci exhibited loss-of-heterozygosity-associated retention of alternative structural alleles. Direction-specific genetic perturbations reproduced adaptive fitness benefits through both increased and decreased gene activity, with associated trade-offs. Together, these findings support the genomic equalizer model, demonstrating how pre-existing tandem architecture provides recurrently accessible genomic states that contribute to adaptation despite divergent evolutionary trajectories.

## INTRODUCTION

Microbial biomanufacturing requires cells to maintain growth and metabolic activity under multiple process stresses, including product toxicity, low pH, osmotic stress, elevated temperature, and inhibitors present in renewable feedstocks. These interacting stresses can constrain strain performance and complicate rational engineering because stress tolerance emerges from complex interactions among metabolism, regulation, and cellular physiology^1^. Adaptive laboratory evolution (ALE) provides a powerful approach for improving microbial robustness by exposing populations to defined selection pressures, allowing beneficial genetic changes to emerge and become enriched through natural selection. Beyond strain improvement, ALE provides an experimental framework for investigating adaptation by linking evolving phenotypes to genomic changes sampled over time^2,3^. However, evolutionary outcomes are often difficult to interpret and reproduce through targeted engineering. Adaptation can involve multiple interacting genetic changes and generate fitness trade-offs, such that increased tolerance to one stress may compromise growth or performance under other conditions^4,5^. Furthermore, lineage-specific evolutionary trajectories, genetic hitchhiking, and clonal interference complicate the identification of causal adaptive changes^6^. These limitations highlight the need for evolutionary principles that can help predict which genomic changes are repeatedly accessible to selection and distinguish functionally consequential adaptive states from the broader complexity of genome evolution.

*Pichia kudriavzevii* (*Issatchenkia orientalis*) provides an attractive system for investigating these principles. This non-conventional yeast combines intrinsic tolerance to low pH and other industrial stresses with an expanding genetic and metabolic-engineering toolkit, making it a promising chassis for sustainable biomanufacturing^7,8^. More broadly, non-conventional yeasts offer opportunities to investigate adaptive mechanisms that may be difficult to resolve in conventional model organisms, particularly when naturally evolved stress tolerance is coupled with complex genome organization^9^. *P. kudriavzevii* has been engineered for production of organic acids and platform chemicals, including succinic acid, 3-hydroxypropionic acid, and citramalic acid^7,10–12^. Recent studies have further demonstrated its ability to produce organic acids directly from lignocellulosic hydrolysates under industrially relevant stress conditions^13^. Importantly, *P. kudriavzevii* possesses a predominantly diploid genome and propagates primarily through clonal growth, providing an opportunity to investigate how heritable variation arises and is selected through mechanisms beyond conventional meiotic recombination. These properties make *P. kudriavzevii* a useful system for investigating how genome architecture influences the accessibility and repeatability of adaptive genomic changes.

In our companion population-genomics study, we integrated natural genetic diversity, quantitative multi-stress phenotyping, and machine-learning-assisted genotype–phenotype analysis to identify tandem paralogs (TPs) as recurrent dosage-associated features of stress tolerance^14^. TP loci exhibited elevated structural variability, including copy-number variation (CNV) and alternative structural configurations, and were enriched for functions associated with environmental adaptation. Nearly half of the 108 annotated TPs in *P. kudriavzevii* (52/108) encode predicted transporters, consistent with the importance of membrane transport and chemical homeostasis in microbial stress responses^15,16^. Several TP loci also exhibited pleiotropic effects across multiple stress conditions, suggesting that changes in their dosage can influence diverse adaptive phenotypes. These observations led us to propose the genomic equalizer model, in which tandem gene architecture provides a reservoir of accessible, heritable dosage states that can be generated or exposed through genome restructuring and subsequently shaped by selection^14^. The model makes a testable evolutionary prediction: if tandem architecture biases the availability of adaptive genomic states, independently evolving populations exposed to the same selective pressure should repeatedly recruit TP dosage changes despite following distinct genome-wide evolutionary trajectories. However, whether such recurrence occurs during ongoing adaptation, how these dosage states arise, and whether they contribute directly to fitness remain unresolved.

Here, we experimentally test the genomic equalizer model using long-term ALE of *P. kudriavzevii* under progressively increasing citramalate stress. We hypothesized that pre-existing TP architecture provides recurrently accessible and heritable dosage states, leading independent populations to converge on similar TP-associated genomic solutions despite divergent evolutionary histories. To test this hypothesis, we performed automated, time-resolved ALE and combined whole-genome sequencing with machine-learning-assisted analysis to identify recurrent dosage changes across independently evolving populations. We then used long-read sequencing to reconstruct the structural mechanisms underlying these changes, including tandem-array remodeling and LOH-mediated retention of alternative structural alleles. Finally, we employed targeted genetic perturbations to determine whether dosage changes in the directions observed during evolution confer corresponding fitness benefits. Together, these experiments provide a direct test of the genomic equalizer model and investigate how pre-existing genome architecture can shape evolutionary repeatability and reveal functionally actionable adaptive states.

## RESULTS

### Automated ALE establishes an experimental system for testing evolutionary repeatability

To test whether the genomic equalizer model predicts recurrently accessible genomic states during adaptation, we subjected *P. kudriavzevii* to long-term ALE under progressively increasing citramalate concentrations. Citramalate was selected as a defined chemical stress that imposes strong selection on this industrially relevant yeast. The parental SD108 strain grew robustly at 25–30 g/L citramalate, exhibited delayed growth at 35 g/L, and showed little or no growth at 40–50 g/L. We therefore initiated evolution at 35 g/L, imposing substantial selective pressure while maintaining measurable growth (Fig. S1).

Four independent populations were initiated and propagated in parallel using the Illinois Biological Foundry for Advanced Biomanufacturing (iBioFAB) robotic platform, which automated serial transfers and growth monitoring as citramalate concentrations were increased stepwise (Fig 1A). Evolution continued for approximately one year, reaching a maximum selection concentration of 110 g/L before growth could no longer be sustained. Frozen stocks were collected at each transfer to preserve the evolutionary trajectories for subsequent phenotypic and genomic analyses. During subsequent isolate characterization, one population exhibited a pronounced growth defect under non-stress conditions and was excluded from comparative analysis. The remaining three populations, designated Batches A–C, were analyzed in detail.

**Figure 1.**
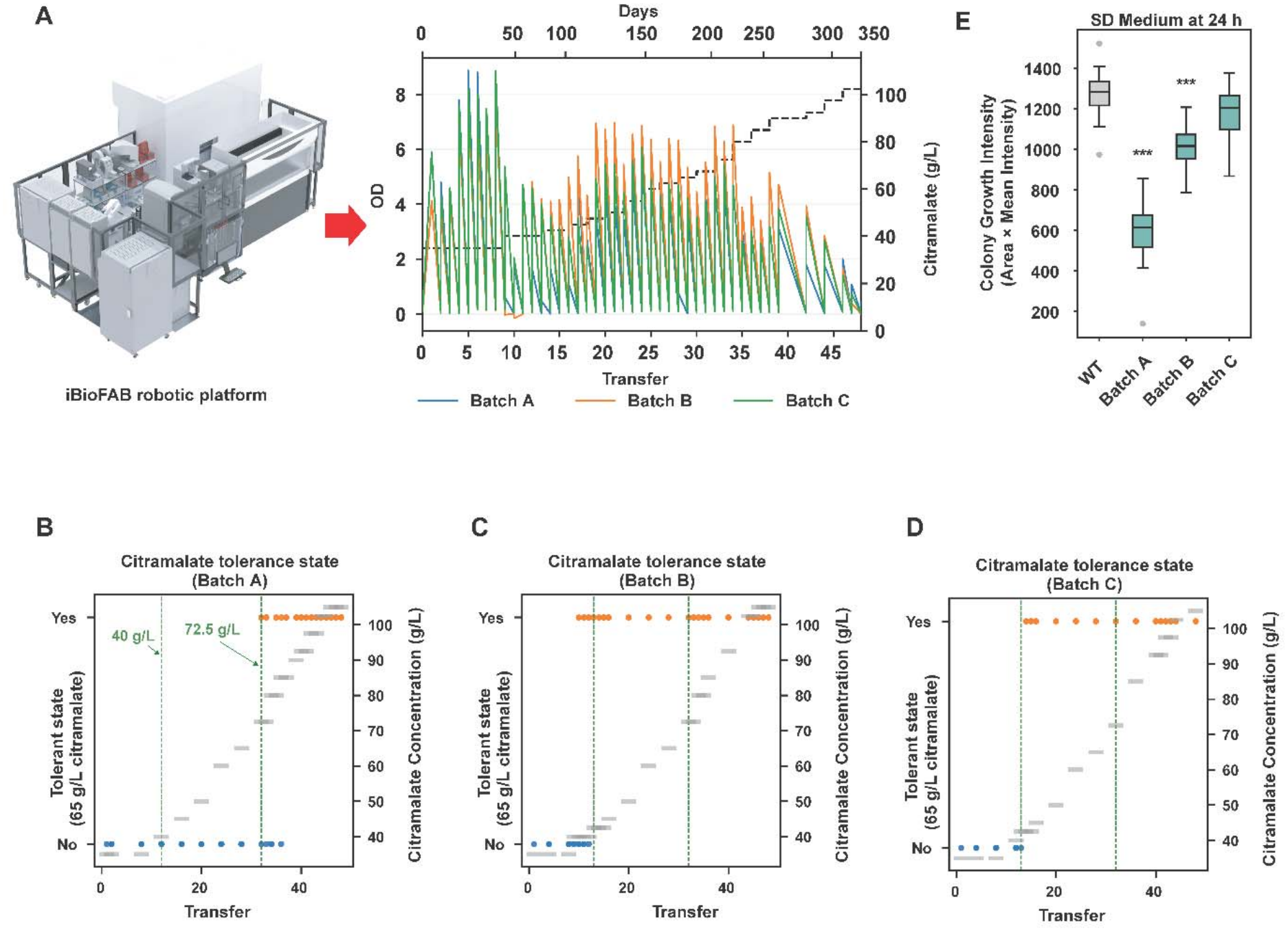
Automated adaptive laboratory evolution reveals distinct trajectories of citramalate adaptation and associated growth trade-offs. (A) Overview of automated ALE using the Illinois Biofoundry for Advanced Biomanufacturing (iBioFAB) robotic platform. Three independent *P. kudriavzevii* populations (Batches A–C) were propagated under progressively increasing citramalate concentrations. Growth trajectories are shown as optical density (OD) across transfers, with blue, orange, and green lines representing Batches A, B, and C, respectively. The black dashed staircase indicates the selection concentration, and the upper axis shows elapsed time in days. (B–D) Time-resolved emergence of citramalate tolerance in Batches A (B), B (C), and C (D). Each point represents a sequenced isolate classified as tolerant (orange; maximum OD600 > 1) or non-tolerant (blue) at 65 g/L citramalate. Gray horizontal segments indicate selection concentrations, and green dashed lines mark transfers reaching 40 and 72.5 g/L. Isolates were selected to capture temporal and phenotypic diversity; thus, their tolerance states do not represent population frequencies. (E) Growth of parental SD108 (WT) and endpoint isolates from Batches A–C under non-stress conditions. Colony growth was quantified after 24 h on synthetic defined (SD) medium as colony area multiplied by mean intensity. Boxplots show colony-growth distributions, revealing lineage-dependent growth penalties. Asterisks indicate significant differences relative to WT (*P* < 0.05; \*\**P* < 0.001).

To resolve the emergence of adaptive phenotypes, we recovered single-colony isolates from archived populations and assessed their growth under citramalate stress. An initial screen at 60 g/L, followed by denser sampling at 65 g/L, identified evolutionary intervals associated with increased tolerance (Fig. S2). Isolates were selected across transfers and across the observed phenotypic range, including sibling colonies exhibiting divergent growth phenotypes, to capture both temporal and within-transfer heterogeneity. In total, 168 isolates were selected for whole-genome sequencing, including 124 classified as tolerant and 44 as non-tolerant at 65 g/L citramalate (Fig. 1B-D, Fig. S2, and Table S1).

All three populations ultimately acquired high citramalate tolerance, but their phenotypic trajectories differed. Batches B and C acquired tolerant isolates near 40 g/L citramalate, whereas Batch A did not reach a comparable tolerant state until selection exceeded 72.5 g/L (Fig. 1B-D). The evolved populations also differed in growth under non-stress conditions. Final tolerant isolates from Batch A exhibited the largest growth penalty, followed by Batch B, whereas Batch C showed the smallest reduction (Fig. 1E). Thus, independent populations exposed to the same selection regime reached similar tolerance endpoints through distinct temporal trajectories and with different fitness costs. These differences provided an experimental framework for investigating whether recurrent adaptive genomic states could be identified despite variation in evolutionary history and phenotypic outcomes.

### Independent populations undergo distinct genome-wide restructuring

We next examined the genomic changes underlying these divergent evolutionary trajectories. Across the three populations, 87.5–92.7% of short-variant differences relative to the parental strain were attributable to LOH at pre-existing heterozygous sites rather than newly acquired alleles (Fig. 2A). Thus, LOH accounted for most classified short-variant differences during ALE, highlighting the importance of genome restructuring in the evolution of this predominantly clonal diploid yeast. Similar contributions of LOH and structural variation to yeast genome evolution have been reported previously^17,18^.

**Figure 2.**
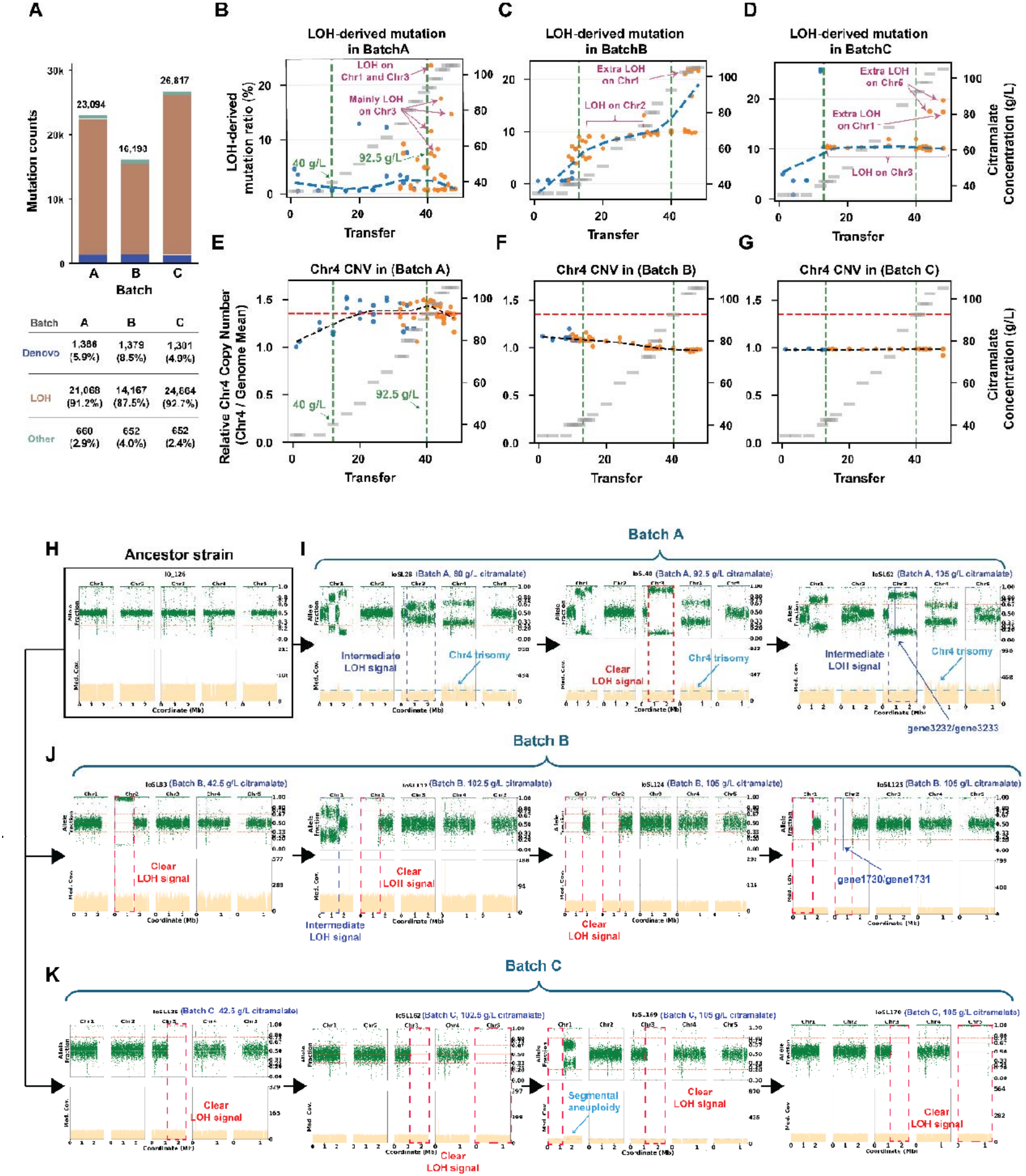
Independent ALE populations undergo distinct chromosome-scale genomic restructuring during citramalate adaptation. **(A)** Composition of SNP and short-indel genotype differences relative to parental SD108 across Batches A–C. Bars show total variant counts, classified as *de novo*, LOH-derived, or other, with numbers and percentages summarized in the accompanying table. LOH-derived changes accounted for 87.5–92.7% of all differences. **(B–D)** Time-resolved LOH-derived genotype transitions in Batches A (B), B (C), and C (D). The LOH-derived mutation ratio represents parental heterozygous sites becoming homozygous for either parental allele divided by all sites with comparable diploid genotype calls. Magenta annotations identify major chromosome-specific LOH events. **(E–G)** Relative Chr4 copy number in Batches A (E), B (F), and C (G), calculated as mean Chr4 coverage divided by mean coverage of the remaining nuclear chromosomes. The red dashed line indicates the threshold (1.35) for putative Chr4 trisomy. Chr4 dosage increased in Batch A but remained near the expected disomic level in Batches B and C. In (B–G), each point represents a sequenced isolate, colored blue (non-tolerant) or orange (tolerant) according to growth at 65 g/L citramalate. Dashed curves indicate LOWESS trends, gray segments show selection concentrations, and green dashed lines mark transfers reaching 40 and 92.5 g/L citramalate. **(H–K)** Representative genome-wide allele-fraction (green, upper tracks) and median sequencing-depth (yellow, lower tracks; 1-kb windows) profiles across chromosomes 1–5. Genomic coordinates are shown in megabases, with sequencing-depth scales specific to each isolate. Red dashed outlines mark clear LOH, blue outlines indicate intermediate allele-fraction patterns consistent with heterogeneous or incompletely resolved LOH states, and cyan annotations indicate aneuploidy. Arrows show temporal sampling order, not confirmed direct ancestry. **(H)** Ancestral SD108 genome. **(I)** Batch A isolates showing complex Chr1 allele-fraction patterns, Chr4 trisomy, and later Chr3 LOH; the gene3232/gene3233 locus is indicated in the endpoint isolate. **(J)** Batch B isolates showing early left-arm Chr2 LOH followed by additional Chr1 LOH; the gene1730/gene1731 locus is indicated in the endpoint isolate. **(K)** Batch C isolates showing persistent right-arm Chr3 LOH, with additional lineage-specific LOH and segmental aneuploidy at later transfers.

Despite this common feature, the chromosome-scale trajectories differed markedly among populations (Fig. 2, Figs S3-5). Batch B acquired LOH on the left arm of Chr2 near 40 g/L citramalate, followed by an additional Chr1 LOH state in a subset of isolates after selection exceeded 92.5 g/L. Batch C acquired LOH on the right arm of Chr3 near 40 g/L, and this state persisted as selection intensified. Batch A followed a more heterogeneous trajectory: Chr4 dosage increased near 40 g/L and reached the range consistent with trisomy at later transfers, whereas Chr3 LOH became more pronounced at higher citramalate concentrations. Allele-fraction profiles also revealed complex Chr1 configurations in Batch A, including intermediate patterns that did not resolve into uniform LOH states.

Major chromosome-scale changes were temporally associated with two increases in selection intensity, near 40 g/L and above 92.5 g/L citramalate. At these transitions, the populations exhibited distinct combinations of LOH and chromosome dosage changes, indicating that similar selective pressures were accompanied by different genomic responses. Because the individual fitness effects of these chromosome-scale events were not directly tested, their temporal associations do not establish causal adaptive transitions.

Taking together, the three populations explored substantially different genome-wide configurations during adaptation to the same chemical stress. This divergence provided a stringent setting in which to test the central prediction of the genomic equalizer model: whether particular genomic architectures nevertheless provide dosage states that are repeatedly recruited across independent evolutionary trajectories.

### Independent evolution repeatedly recruits tandem-paralog dosage states

We next tested whether TP-associated copy-number changes were repeatedly recruited during ALE despite the distinct genome-wide trajectories. To identify dosage features associated with adaptation without imposing prior candidate selection, we applied MAESTRO to genome-wide CNV profiles from the ALE isolates, independently of the TP candidates identified in our previous natural-isolate analysis (Fig 3A).

**Figure 3.**
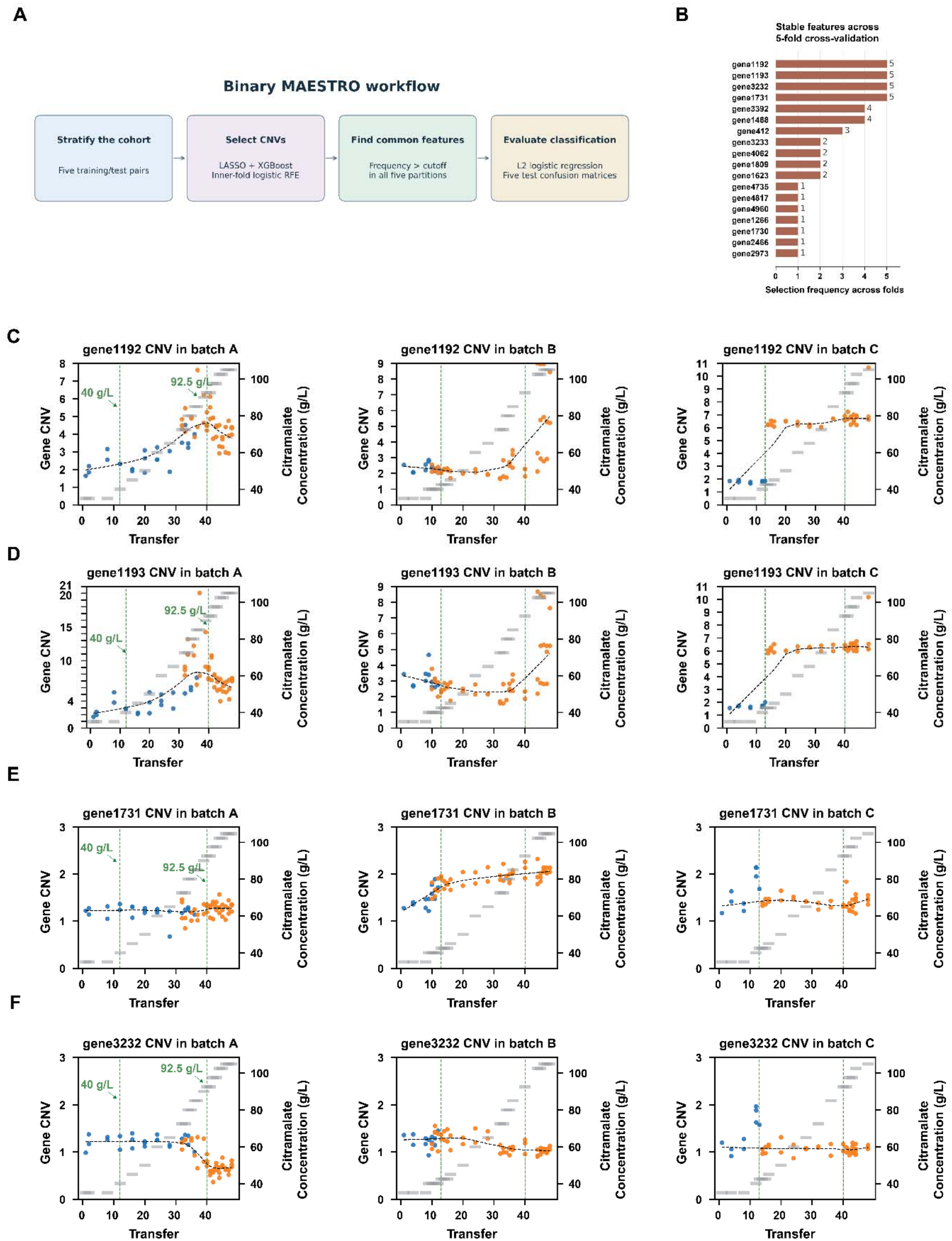
Independent adaptive evolution reveals convergent and lineage-specific tandem-paralog dosage changes. **(A)** MAESTRO workflow for identifying stable CNV features associated with citramalate tolerance during ALE. Genome-wide CNV profiles and binary tolerance classifications at 65 g/L citramalate were analyzed using stratified five-fold cross-validation. Within each training partition (∼80% of isolates), feature selection involved 10 rounds of nested resampling with 10 outer and 10 inner splits. Candidate features were identified by consensus LASSO–XGBoost screening and refined by recursive feature elimination (RFE) based on validation ROC-AUC. Selection frequencies were aggregated across 1,000 feature sets per training partition. Four features with selection frequencies >0.5 in all five training partitions were retained for logistic regression and evaluation on held-out test sets (∼20% of isolates). **(B)** CNV feature-selection stability across five cross-validation folds. Bars indicate the number of folds in which each feature met the stability criterion. Four tandem-paralog (TP) features—gene1192, gene1193, gene3232, and gene1731—were retained in all five folds. **(C–F)** Time-resolved CNV trajectories of gene1192 (C), gene1193 (D), gene1731 (E), and gene3232 (F) across Batches A–C. Each point represents a sequenced isolate, colored blue (non-tolerant) or orange (tolerant) according to growth at 65 g/L citramalate. Gene copy number is plotted against transfer number (left axis), with gray segments indicating selection concentrations (right axis). Black dashed curves show LOWESS trends, and green dashed lines mark transfers reaching 40 and 92.5 g/L citramalate. Copy-number scales differ among panels. **(C,D)** Gene1192 and gene1193 exhibit convergent amplification across all three populations, emerging near 40 g/L in Batch C and at higher concentrations in Batches A and B. **(E)** Gene1731 dosage increases predominantly in Batch B beginning near 40 g/L. **(F)** Gene3232 dosage decreases specifically in Batch A after selection exceeds 92.5 g/L, remaining comparatively stable in Batches B and C.

Across five cross-validation folds, four CNV features—gene1192, gene1193, gene1731, and gene3232— were consistently selected as predictors of tolerance at 65 g/L citramalate (Fig. 3B and Fig. S6). All four features belonged to TP loci. The CNV-based models showed strong classification performance on held-out isolates, indicating reproducible associations between these dosage features and the measured tolerance phenotype. Notably, the analysis independently recovered the same class of structurally variable loci previously implicated in stress tolerance through natural population genomics. This correspondence provided the first experimental link between the genomic architecture identified from natural diversity and the genomic states recruited during ongoing adaptation.

We next traced these four features through the three evolutionary trajectories. Gene1192 and gene1193 exhibited the strongest pattern of convergence, with copy number increasing independently in all three populations, although the timing and magnitude of amplification differed (Fig. 3C and D). Batch C acquired increased dosage near 40 g/L citramalate and retained the amplified state as selection intensified. Batches A and B showed stronger amplification at higher concentrations, particularly after selection exceeded 92.5 g/L. Gene1192 and gene1193 were also transcriptionally induced by citramalate exposure (Fig. S6G), consistent with their involvement in the cellular stress response.

The remaining TP features exhibited more lineage-specific changes. Gene1731 dosage increased predominantly in Batch B beginning near 40 g/L citramalate, whereas gene3232 dosage decreased specifically in Batch A after selection exceeded 92.5 g/L (Fig. 3E and F). Thus, TP dosage changed in both directions during adaptation: gene1192/gene1193 amplification recurred across all three populations, while other TP loci underwent lineage-specific increases or decreases. These observations indicate that recurrent TP-associated adaptation does not simply involve increasing gene copy number, but encompasses alternative dosage states at different loci.

Gene1192 and gene1193 are homologous to members of the *ENA* family in *S. cerevisiae*, in which gene dosage has been implicated in cation tolerance^19^. Dosage variation at other yeast stress-response loci, including *ERG11*, has likewise been associated with adaptation^20^. The distinctive finding here, however, is that the same tandem locus underwent repeated amplification in three independently evolving populations despite their substantially different genome-wide trajectories.

Together, these results reveal a contrast between genome-wide evolutionary contingency and locus-level repeatability. Although independent populations accumulated different chromosome-scale changes and lineage-specific TP dosage states, all three converged on increased gene1192/gene1193 dosage. This recurrence supports the central prediction of the genomic equalizer model that pre-existing tandem architecture can provide heritable dosage states repeatedly recruited during adaptation.

### Tandem architecture provides multiple structural routes to heritable genomic variation

The recurrent recruitment of TP dosage states raised a mechanistic question: how do these states arise during clonal adaptation? We first examined whether the convergent gene1192/gene1193 amplification reflected expansion of the pre-existing tandem locus or duplication elsewhere in the genome.

Illumina sequencing identified increased copy number at gene1192/gene1193, and Nanopore sequencing of endpoint isolates from all three populations independently confirmed strong local amplification.

Sequencing depth across the locus was approximately 6.5- to 7.9-fold higher than adjacent genomic regions (Fig. S7A). Individual Nanopore reads contained multiple locally organized copies, supporting expansion of the native tandem array. A recurrent 23-bp deletion within the intergenic region (IGΔ23) provided a structural landmark for resolving individual repeat units. Consecutive IGΔ23 landmarks were separated by approximately 4.3 kb and maintained the same orientation, revealing an expanded head-to-tail tandem organization (Fig. 4A and Fig. S8).

**Figure 4.**
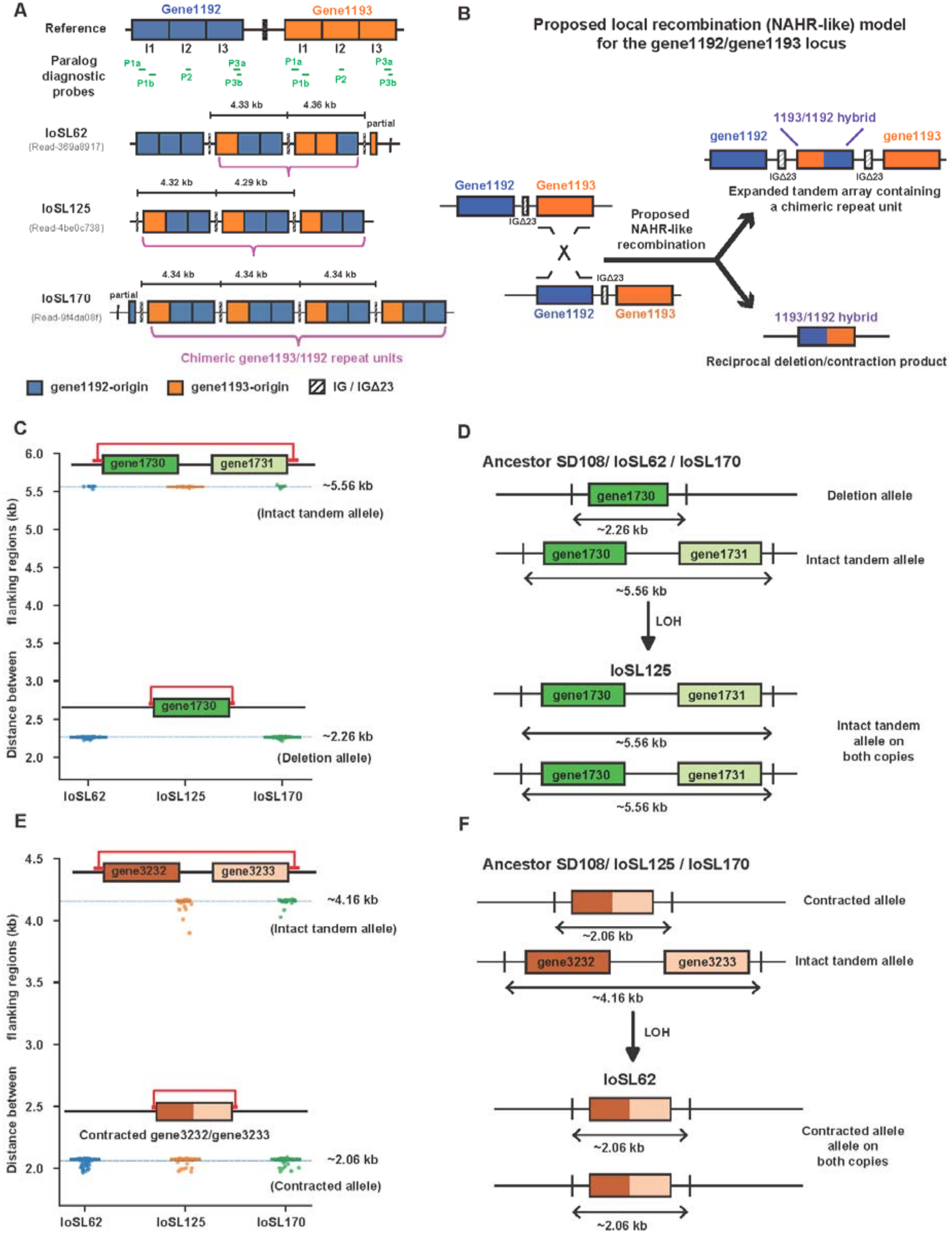
Tandem gene architecture enables local sequence remodeling and LOH-mediated changes in structural alleles. **(A)** Nanopore long-read reconstruction of the amplified gene1192/gene1193 locus in endpoint isolates IoSL62 (Batch A), IoSL125 (Batch B), and IoSL170 (Batch C). The reference organization and paralog-diagnostic regions (I1–I3) are shown above representative reads. Probes P1a, P1b, P2, P3a, and P3b distinguish gene1192-derived (blue) and gene1193-derived (orange) sequences. Hatched boxes indicate intergenic regions containing the recurrent 23-bp deletion (IGΔ23), used as a structural landmark. Consecutive IGΔ23 landmarks separated by approximately 4.3 kb delineate head-to-tail tandem units; distances are indicated above the reads, and truncated units are labeled *partial*. Chimeric repeat units containing sequences from both paralogs were detected in all three isolates. Read identifiers are shown to the left. **(B)** Proposed non-allelic homologous recombination (NAHR)-like mechanism for tandem-array expansion and paralog sequence shuffling. Recombination between homologous sequences could generate an expanded array containing a chimeric gene1193/gene1192 unit and a reciprocal deletion/contraction product. The precise recombination pathway and reciprocal products remain unverified. **(C)** Nanopore characterization of alternative gene1730/gene1731 structural alleles. Each point represents a locus-spanning read, plotted by the distance between upstream and downstream flanking anchors. The intact tandem allele (∼5.56 kb) contains both genes, whereas the deletion allele (∼2.26 kb) lacks gene1731. **(D)** Schematic of LOH-mediated retention of the intact gene1730/gene1731 allele. Ancestral SD108, IoSL62, and IoSL170 contain one intact and one deletion allele, whereas Batch B endpoint IoSL125 retains the intact allele on both homologs following Chr2 LOH, increasing gene1731 dosage without local amplification. **(E)** Nanopore characterization of gene3232/gene3233 structural alleles, as in (C). The intact tandem allele (∼4.16 kb) contains both genes, whereas the contracted allele (∼2.06 kb) lacks the intact gene3233 configuration. IoSL62 predominantly carries the contracted allele, whereas IoSL125 and IoSL170 retain both configurations. **(F)** Schematic of LOH-mediated retention of the contracted gene3232/gene3233 allele. Ancestral SD108, IoSL125, and IoSL170 contain one intact and one contracted allele, whereas Batch A endpoint IoSL62 retains the contracted allele on both homologs following Chr3 LOH, reducing gene3233 dosage. In (C,E), distances represent separation between the midpoints of flanking anchors rather than gene lengths. Schematics are not to scale.

We next used paralog-specific sequence differences to examine the composition of individual repeat units. Strikingly, the amplified arrays contained chimeric units combining gene1193-derived upstream sequences with gene1192-derived downstream sequences, revealing sequence shuffling between the tandem paralogs (Fig. 4A). Similar chimeric architectures were detected in all three endpoint isolates, demonstrating that recurrent amplification was accompanied by remodeling of paralog sequence composition rather than simple repetition of intact ancestral gene units. Gene1192 and gene1193 share 95.3% sequence identity across a 2,991-bp homologous region, providing extensive similarity that could facilitate recombination between tandem copies. The reconstructed structures are consistent with local recombination or an NAHR-like mechanism capable of coupling copy-number expansion with paralog sequence shuffling, although the specific DNA-repair pathway remains unresolved (Fig. 4B)^21^.

The other TP loci revealed a distinct route to dosage variation involving pre-existing structural alleles. At gene1730/gene1731, Nanopore sequencing resolved an approximately 5.56-kb intact tandem allele and a 2.26-kb deletion allele in the ancestral genome (Fig. 4C). The Batch B endpoint isolate IoSL125 retained the intact tandem configuration on both homologs. Together with the Chr2 LOH observed in this isolate, these results support LOH-mediated loss of the deletion allele and homozygous retention of the intact tandem configuration rather than independent local amplification (Fig. 4D and Fig. S7B).

At gene3232/gene3233, long-read sequencing similarly identified alternative ancestral configurations comprising an approximately 4.16-kb intact tandem allele and a 2.06-kb contracted allele (Fig. 4E). The Batch A endpoint isolate IoSL62 retained the contracted configuration on both homologs, coincident with Chr3 LOH. Thus, the reduction in gene3232/gene3233 dosage is consistent with LOH-mediated retention of a pre-existing contracted allele rather than a newly generated deletion (Fig. 4F and Fig. S7C).

Together, these findings identify two complementary routes through which tandem architecture contributes to heritable genomic variation. At gene1192/gene1193, expansion of the pre-existing array was accompanied by sequence shuffling between homologous paralogs, generating variation in both copy number and sequence composition. At gene1730/gene1731 and gene3232/gene3233, LOH altered the representation of pre-existing structural alleles, producing alternative dosage states without requiring new local duplication or deletion events. Thus, tandem organization provides a genomic substrate from which diverse heritable states can be generated or exposed during clonal evolution, offering a structural basis for the genomic equalizer model.

### Direction-specific genetic perturbations functionally test adaptive TP dosage states

Having established that TP dosage states were repeatedly recruited during ALE and arose through distinct structural routes, we next asked whether the observed dosage changes contributed directly to the adaptive phenotype. To test this prediction, we selected two contrasting evolutionary patterns for functional analysis: the convergent amplification of gene1192/gene1193 across all three populations and the Batch A-specific contraction of gene3232/gene3233. These loci provided an opportunity to determine whether increasing or decreasing TP dosage in the directions observed during evolution could confer corresponding fitness benefits.

We first examined the convergent gene1192/gene1193 amplification. Independent overexpression of gene1192 or gene1193 increased citramalate tolerance relative to the corresponding control, reproducing the direction of the dosage change observed across all three ALE populations (Fig. 5A and B). Both perturbations, however, reduced growth in the absence of citramalate. Thus, increased expression at this locus conferred an environment-dependent fitness benefit rather than a general improvement in growth, consistent with selection favoring alternative dosage states under different conditions.

**Figure 5.**
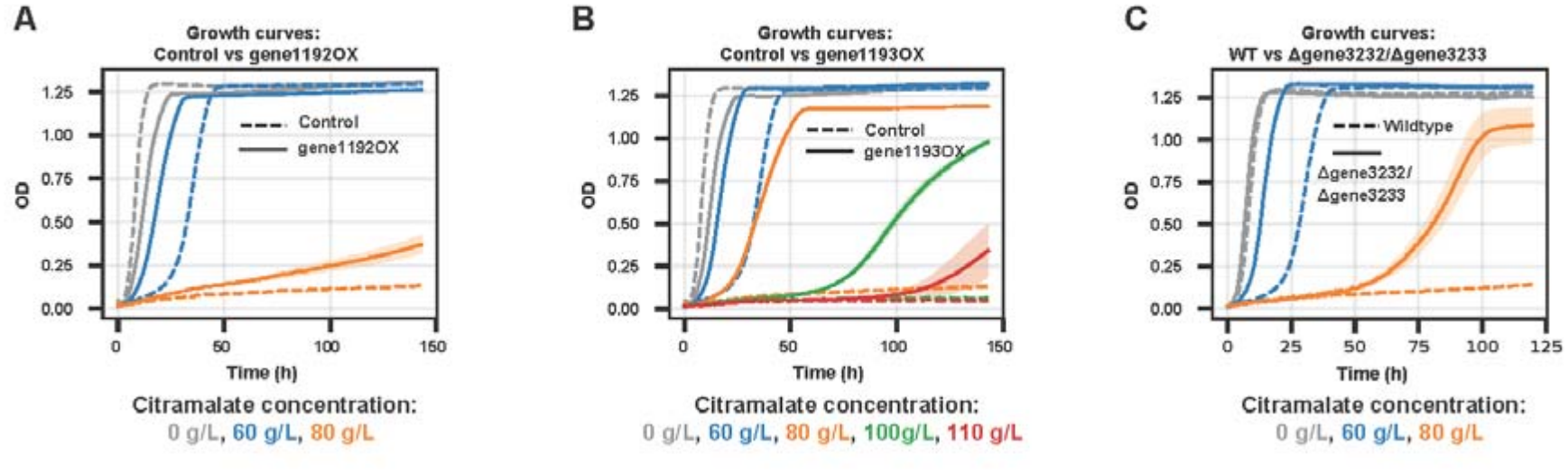
Direction-specific genetic perturbations reproduce adaptive fitness effects associated with TP dosage changes. Growth curves of parental *P. kudriavzevii* SD108 and engineered strains under increasing citramalate concentrations. **(A)** Growth of gene1192-overexpressing (gene1192 OX) and vector-control strains at 0, 60, and 80 g/L citramalate. **(B)** Growth of gene1193-overexpressing (gene1193 OX) and vector-control strains at 0, 60, 80, 100, and 110 g/L citramalate. **(C)** Growth of the gene3232/gene3233 disruption mutant (Δgene3232/Δgene3233) and wild-type strain at 0, 60, and 80 g/L citramalate. Solid and dashed lines represent engineered and corresponding control strains, respectively; colors indicate citramalate concentrations as labeled beneath each panel. Gene1192 or gene1193 overexpression and gene3232/gene3233 disruption improved growth under citramalate stress, consistent with the directions of TP dosage changes observed during ALE. Growth was monitored by optical density (OD) over time. Shaded regions indicate standard deviations from three technical replicates (*n* = 3).

We next tested the opposite direction of dosage change. During Batch A evolution, the gene3232/gene3233 locus underwent a reduction in copy number at higher citramalate concentrations. Disruption of gene3232/gene3233 in the ancestral background increased citramalate tolerance, matching the direction of the evolved dosage change (Fig. 5C). However, the same perturbation reduced tolerance to several other industrial and antifungal stresses, revealing pleiotropic costs associated with this dosage state.

These experiments demonstrate that altering TP dosage in the directions observed during evolution can reproduce adaptive fitness effects, even when different loci are favored in opposite directions. Increased expression of gene1192 or gene1193 and disruption of gene3232/gene3233 both improved tolerance to the selected stress, despite representing contrasting dosage changes. Importantly, the associated fitness costs demonstrate that these changes are not universally beneficial and that the effects of TP dosage depend on the selective environment.

Together with the recurrent TP dosage trajectories and structural reconstruction, these functional results provide experimental support for the genomic equalizer model. Tandem architecture supplies alternative heritable dosage states, while selection can favor increases or decreases at individual loci according to their fitness consequences. The correspondence between evolutionarily recruited dosage states and their reconstructed phenotypic effects establishes a functional connection between pre-existing genome architecture, evolutionary repeatability, and adaptation.

## DISCUSSION

Understanding how genome architecture influences the availability and selection of adaptive variation remains a central challenge in evolutionary biology, particularly in predominantly clonal diploid microorganisms capable of extensive genome restructuring. In our previous population-genomics study, we identified TPs as structurally variable loci associated with diverse stress phenotypes and proposed the genomic equalizer model, in which tandem organization provides accessible and heritable dosage states that can be shaped by selection^14^. Here, we experimentally tested this model through time-resolved ALE. Despite distinct genome-wide evolutionary trajectories, three independent populations repeatedly increased gene1192/gene1193 dosage. Long-read structural reconstruction revealed multiple routes to TP dosage variation, including tandem-array expansion, paralog sequence shuffling, and LOH-mediated retention of pre-existing structural alleles. Targeted genetic perturbations further demonstrated that changing TP dosage in the directions observed during evolution could reproduce adaptive fitness effects. Together, these findings provide experimental support for the genomic equalizer model, linking pre-existing tandem gene architecture to recurrently accessible adaptive genomic states.

The contrast between genome-wide divergence and locus-specific convergence illustrates how genome architecture may influence evolutionary repeatability without determining a single adaptive trajectory. The three populations acquired distinct chromosome-scale LOH and aneuploidy states, with major genomic changes observed near 40 g/L and above 92.5 g/L citramalate. Batch A exhibited particularly complex allele-fraction patterns despite single-colony isolation, suggesting that some recovered colonies may have contained genetically heterogeneous cells. Because *P. kudriavzevii* can exhibit pseudohyphal growth and stress-associated morphological changes^22,23^, multicellular colony-forming units may have contributed to this heterogeneity, although diversification during colony expansion or alternative genomic configurations cannot be excluded. These observations highlight the difficulty of reconstructing evolutionary trajectories in diploid yeasts, where large-scale genome restructuring and potentially heterogeneous populations complicate genotype interpretation. Nevertheless, all three populations converged on increased gene1192/gene1193 dosage despite their different genomic backgrounds and fitness costs. This recurrence suggests that tandem architecture can bias the genomic states repeatedly accessible to selection, even when broader evolutionary trajectories remain contingent. The temporal clustering of chromosome-scale changes may reflect increasing selective demands, although the fitness contributions of individual events and the existence of discrete adaptive thresholds remain unresolved.

Structural reconstruction provided a mechanistic explanation for how tandem architecture can generate or expose alternative heritable states. At gene1192/gene1193, amplification occurred through expansion of the native tandem array and was accompanied by chimeric repeat units combining sequences derived from both paralogs. These structures demonstrate that tandem loci can support not only quantitative changes in gene dosage but also natural sequence shuffling between homologous paralogs, potentially expanding the diversity of genomic configurations accessible during adaptation. The high sequence similarity between gene1192 and gene1193 provides a plausible substrate for local recombination, consistent with an NAHR-like mechanism^21^. Although the chimeric structures were observed across independently evolved populations, whether they arose de novo during ALE or were enriched from pre-existing variants remains unresolved. Their functional consequences also remain to be determined. At gene1730/gene1731 and gene3232/gene3233, by contrast, LOH was associated with retention of pre-existing intact or contracted structural alleles, altering dosage without requiring new local duplication or deletion events. Thus, the genomic equalizer is not a single mutational mechanism but an architectural property that provides multiple routes to heritable dosage and sequence variation.

Functional perturbations further demonstrated that TP-associated adaptation is directional and environment dependent. Overexpression of gene1192 or gene1193 increased citramalate tolerance, whereas disruption of gene3232/gene3233 produced a similar benefit despite representing the opposite direction of dosage change. These observations establish that increasing or decreasing the activity of different TP loci can confer fitness benefits consistent with their evolutionary dosage trajectories.

However, the benefits were accompanied by pleiotropic costs: gene1192/gene1193 overexpression impaired growth in the absence of citramalate, while gene3232/gene3233 disruption reduced tolerance to other industrial and antifungal stresses^14^. Thus, adaptation does not simply favor maximal gene dosage. Rather, the fitness consequences of TP dosage depend on the locus and selective environment, with different dosage states potentially favored under different conditions. Importantly, these perturbations tested the functional consequences of altering gene expression or activity in the evolved direction rather than precisely reconstructing the structural alleles selected during ALE.

Beyond demonstrating recurrent TP dosage changes, this study illustrates how an evolutionary model derived from natural genetic diversity can be tested through independent experimental evolution. Genome-wide sequencing revealed extensive LOH, aneuploidy, and lineage-specific changes that would complicate interpretation based solely on evolved endpoint isolates. Guided by the genomic equalizer model, we used MAESTRO to independently identify TP-associated dosage features, traced their recurrence during ALE, and reconstructed their underlying structural configurations. Targeted perturbations then established that selected dosage changes had measurable fitness consequences. This integration connects a population-genomic hypothesis to evolutionary recurrence, structural mechanisms, and functional validation. However, recurrent recruitment does not establish whether tandem architecture increases the rate at which new adaptive variants arise or whether selection preferentially enriches variants generated at these loci. Direct measurements of TP-CNV formation rates under control and stress conditions will be necessary to distinguish these possibilities. Similarly, functional characterization of the gene1192/gene1193 chimeric configurations will determine whether paralog sequence shuffling provides adaptive benefits beyond dosage changes. Experiments involving fluctuating selection and additional diploid or polyploid microorganisms will further establish the generality of the model.

Together, our findings establish an experimental connection between tandem gene architecture, evolutionary repeatability, and adaptive fitness. Independent populations traversed distinct genome-wide trajectories yet repeatedly recruited increased dosage at the same tandem locus, while structural reconstruction revealed complementary mechanisms for generating and retaining alternative genomic states. These observations support the genomic equalizer model as a framework in which pre-existing genome architecture influences the accessibility of heritable variation, providing recurrent opportunities for adaptation despite the complexity and contingency of clonal evolution.

## METHODS

### Strains and culture conditions

*P. kudriavzevii* (*I. orientalis*) SD108 was used as the parental strain for ALE and subsequent genetic perturbation experiments. Yeast strains were routinely cultured in yeast extract–peptone–dextrose (YPD) medium and preserved as frozen glycerol stocks at −80 °C. For ALE, YPD medium contained 10 g/L yeast extract, 20 g/L peptone, and 40 g/L glucose, supplemented with potassium citramalate (Sigma-Aldrich, catalog no. 27455-1G-F; CAS 1030365-02-6).

To determine the initial selection concentration, parental SD108 was cultured in YPD supplemented with 25–50 g/L potassium citramalate, and growth was monitored by optical density at 600 nm (OD600). Based on these measurements, 35 g/L citramalate was selected as the starting concentration for ALE.

### Automated adaptive laboratory evolution

ALE was performed using the iBioFAB robotic platform. The automated workflow was coordinated using Thermo Scientific Momentum scheduling software and integrated a Cytomat 2C incubator, Combi reagent dispenser, Tecan Infinite M1000 Pro plate reader, Azenta Fortitude A4S heat sealer, Azenta Xpeel automated seal remover, and Tecan Fluent 1080 liquid handler.

Four independent evolutionary populations were initiated in parallel in 96-deepwell plates (Thermo Fisher Scientific, catalog no. 278743). Each population was inoculated into YPD supplemented with 35 g/L potassium citramalate. Plates were sealed with gas-permeable membranes and incubated in the Cytomat with shaking at 900 rpm. Once substantial growth was observed, cultures were diluted in water using 96-well flat-bottom plates (Thermo Fisher Scientific, catalog no. 167008), and cell density was measured using the integrated plate reader. Fresh medium containing the designated citramalate concentration was dispensed into the next column, followed by transfer of 5 µL culture from the preceding column.

Citramalate concentrations were increased stepwise over successive transfers until the populations could no longer sustain growth. Evolution continued for approximately one year, reaching a maximum selection concentration of 110 g/L. At each transfer, aliquots were collected, preserved as frozen stocks, and stored at −80 °C for subsequent phenotypic and genomic analyses.

### Isolation and citramalate tolerance assessment of ALE isolates

Archived ALE populations were recovered in 96-deepwell plates containing YPD without citramalate and cultivated to saturation in the Cytomat incubator. Cultures were diluted in 96-well flat-bottom plates, and cell density was measured using the integrated plate reader. Cultures were subsequently normalized using a Tecan Fluent liquid handler and consolidated into Echo-compatible 384-well source plates. A Beckman Coulter Echo 550 acoustic liquid handler was used to dispense 12.5-nL droplets onto agar plates in arrayed positions, allowing recovery of individual colonies. At least eight colonies were isolated from each transfer across the four evolutionary populations, yielding 1,536 single-colony isolates.

Recovered colonies were grown to saturation in YPD, and 5 µL of preculture was inoculated into 200 µL of YPD containing citramalate in 1-mL deepwell plates. Cultures were incubated in a Cytomat 2C incubator with shaking at 900 rpm.

Tolerance was assessed using a two-stage screening strategy. An initial screen tested isolates from every fourth transfer at 60 g/L citramalate to identify evolutionary intervals associated with changes in tolerance. A second, expanded screen tested isolates from every transfer within the identified intervals at 65 g/L citramalate.

During colony isolation and the initial 60 g/L screen, one evolutionary population was found to exhibit severely impaired growth even in the absence of citramalate and was excluded from subsequent 65 g/L phenotyping and comparative genomic analysis. The remaining three populations were designated Batches A–C.

Isolates were classified according to their maximum OD600 during cultivation at 65 g/L citramalate. Isolates with a maximum OD600 greater than 1 were classified as tolerant, whereas those that did not exceed this threshold were classified as non-tolerant.

A total of 168 isolates were selected for whole-genome sequencing to capture both temporal coverage and phenotypic heterogeneity (Table S3). At least one isolate was selected from every fourth transfer, regardless of tolerance phenotype, and additional isolates were selected from intervals associated with changes in tolerance. Priority was given to transfers containing sibling colonies with divergent phenotypes. Where possible, isolates spanning low, intermediate, and high maximum OD600 values were selected from the same transfer.

### Genome resequencing and variant calling

Genomic DNA was extracted from yeast cultures using the YeaStar Genomic DNA Kit (Zymo Research). In the original resequencing workflow, genomic DNA was fragmented to approximately 500 bp and used for Illumina library preparation, followed by 150-bp paired-end sequencing on an Illumina NovaSeq platform at the DOE Joint Genome Institute.

Filtered sequencing reads were aligned to the *P. kudriavzevii* CBS573 reference genome using BWA-MEM v0.7.17-r1194^24^. Duplicate reads were filtered, and SNPs and short insertions/deletions (indels) were called using GATK HaplotypeCaller v4.1.8.0^25^. HaplotypeCaller was run with the parameters -ploidy 2 -A AlleleFraction -ERC GVCF --minimum-mapping-quality 30 -mbq 30. Joint genotyping was performed using GATK GenomicsDBImport and GenotypeGVCFs.

For ALE-specific variant classification, the joint genotype call set included the parental SD108 strain and evolved isolates. Analysis was restricted to non-mitochondrial sites passing site-level quality filters, excluding variants with QD < 2.0, FS > 30.0, MQ < 40.0, MQRankSum < −12.5, or ReadPosRankSum < −8.0. Sample-level genotype calls with genotype quality (GQ) < 20 or sequencing depth (DP) < 20 were excluded.

For each evolved isolate, retained genotypes were compared with the corresponding parental SD108 genotype. Sites with identical genotypes or missing retained genotype calls in either sample were excluded. *De novo* variants were defined as sites at which an evolved isolate acquired an alternate allele absent from the parental genotype. Loss-of-heterozygosity (LOH)-derived variants were defined as parental heterozygous sites that became homozygous for one of the parental alleles. All remaining non-identical SNP and indel genotype changes were classified as OTHER.

### Genome-wide LOH and chromosome copy-number analysis

To quantify LOH-associated genomic changes during ALE, filtered diploid genotype calls from each evolved isolate were compared with those of parental SD108. Phased and unphased genotypes were converted into unordered allele pairs, and sites with missing or invalid genotype calls were excluded.

LOH-derived transitions were counted when a parental heterozygous genotype became homozygous for one of its constituent alleles in an evolved isolate. The per-isolate LOH-derived transition ratio was calculated by dividing the number of LOH transitions by the total number of sites with retained and comparable diploid genotype calls. Separately, the proportions of LOH-derived, *de novo*, and OTHER genotype changes were calculated among all classified genotype differences relative to the parent.

Chromosome-scale LOH and aneuploidy were characterized using genome-wide allele-fraction and sequencing-depth profiles. Allele fractions were examined at heterozygous variant positions, and median sequencing depth was summarized in 1-kb genomic windows. Chromosome regions exhibiting loss of heterozygous allele-fraction bands were classified as LOH-associated regions. Regions exhibiting intermediate allele-fraction patterns were distinguished from clear LOH states, as these patterns could reflect heterogeneous genomic configurations. Changes in allele fractions were evaluated together with sequencing depth to identify potential chromosome-scale copy-number alterations.

Relative Chr4 dosage was estimated by dividing the mean sequencing coverage of Chr4 by the mean coverage of the remaining nuclear chromosomes. A relative coverage ratio of at least 1.35 was used to identify putative Chr4 trisomy candidates. This threshold was chosen below the theoretical ratio of 1.5 expected for trisomy in an otherwise diploid genome to account for variation in sequencing-depth estimates.

For time-resolved analyses, only sequenced isolates with corresponding phenotypic measurements were included. Genomic changes were plotted against transfer number and the citramalate concentration applied during evolution.

### Gene copy-number variation analysis

Gene-level copy-number variation (CNV) was analyzed using the GATK read-count workflow ^25^. Raw read counts were collected for individual genes using CollectReadCounts with the parameters --format TSV --minimum-mapping-quality 0 --interval-merging-rule OVERLAPPING_ONLY. A panel of normals was generated using CreateReadCountPanelOfNormals, with the CBS573 reference strain IO011 used as the control. Standardized copy ratios were obtained using DenoiseReadCounts and the resulting panel of normals.

Gene copy number was estimated by multiplying the standardized copy ratio by the inferred genomic ploidy. For diploid strains, gene amplification was defined as an estimated copy number greater than 2.3, corresponding to an increase of more than 15% relative to the expected diploid dosage. Reduced copy number was defined as an estimated copy number below 1.7. Gene loss was identified when more than 5% of the gene body lacked sequencing coverage. The resulting gene-level CNV profiles were used to trace dosage changes across the ALE trajectories and as input features for MAESTRO analysis.

### MAESTRO analysis of ALE-associated CNV features

Machine-learning-assisted engineering for stress tolerance rational optimization (MAESTRO) was applied to genome-wide CNV profiles from the ALE isolates to identify dosage features associated with citramalate tolerance. The binary phenotype was defined by growth at 65 g/L citramalate, with tolerant and non-tolerant isolates encoded as 1 and 0, respectively (Table S1). Candidate features identified in the previous natural-isolate population analysis were not supplied to the ALE feature-selection procedure.

The MAESTRO binary classification workflow employed five-fold cross-validation. In each split, 20% of the isolates were reserved as an independent test partition, and the remaining 80% were used for model training and feature selection.

Within each training partition, MAESTRO was run for 10 repeated rounds of nested cross-validation, each comprising 10 outer folds and 10 inner folds. Candidate CNV features were initially screened using L1-penalized logistic regression (α = 0.05) and XGBoost classification^26^. These complementary approaches were used to identify sparse linear associations and nonlinear genotype–phenotype relationships, respectively. Only consensus features supported by both models were retained for further analysis.

Consensus candidates were subsequently refined using recursive feature elimination (RFE) with logistic regression. During RFE, features were removed iteratively, and the model was refitted and evaluated using the matched inner validation data. Feature subsets were compared using the area under the receiver operating characteristic curve (AUC), and the subset yielding the highest validation AUC was retained.

Selected features were aggregated across the repeated nested cross-validation runs to generate feature-selection frequencies. This frequency-based strategy followed the rationale of stability selection, prioritizing features reproducibly retained across resampled datasets rather than features identified in a single model fit.

Conserved features were defined as those retained across all five training-partition summaries with selection frequencies greater than 0.6. Logistic regression models constructed using the conserved features were evaluated on the corresponding held-out test partitions. Model performance was summarized using confusion matrices for the five cross-validation splits.

### Nanopore sequencing of ALE endpoint isolates

Endpoint isolates IoSL62 (Batch A), IoSL125 (Batch B), and IoSL170 (Batch C) were recovered from glycerol stocks and cultivated overnight in YPD at 30 °C. Genomic DNA was extracted using the Quick-DNA Fungal/Bacterial Miniprep Kit (Zymo Research) according to the manufacturer’s instructions. Purified DNA was submitted to Plasmidsaurus for Oxford Nanopore whole-genome sequencing using R10.4.1 chemistry. Nanopore reads were aligned to the CBS573 reference genome using minimap2 with the Oxford Nanopore preset -x map-ont^27^. Alignments were coordinate-sorted using SAMtools^28^.

Reads with primary alignments overlapping genomic intervals surrounding the selected TP loci were extracted for structural analysis. Secondary and supplementary alignments were excluded. The analyzed intervals were Chr1:2,481,500–2,496,000 for gene1192/gene1193, Chr2:605,000–617,000 for gene1730/gene1731, and Chr3:955,500–962,500 for gene3232/gene3233.

### Reconstruction of amplified gene1192/gene1193 tandem arrays

To characterize the amplified gene1192/gene1193 locus, locally extracted Nanopore reads were ranked by full read length, and the 20 longest reads from each endpoint isolate were screened for tandem-array structures.

A recurrent 23-bp deletion within the intergenic region between gene1192 and gene1193 (IGΔ23) was used as a structural landmark. A 200-bp probe spanning the deletion was generated from the surrounding reference sequence and aligned against individual Nanopore reads. Alignments with at least 95% sequence identity and at least 180 bp aligned length were retained.

A complete tandem repeat unit was defined by two neighboring IGΔ23 landmarks in the same orientation, with centers separated by 4.0–4.6 kb. Representative reads were selected by prioritizing those containing the greatest number of consecutive complete tandem units, with full read length used to resolve ties. One representative read per isolate was selected for the main figure, and the three highest-ranking reads per isolate were included in the expanded supplementary analysis.

To distinguish gene1192- and gene1193-derived sequences within individual repeat units, three variant-enriched diagnostic regions (I1–I3) were interrogated using paralog-specific sequence probes. Diagnostic region I1 was represented by probes P1a and P1b, I2 by P2, and I3 by P3a and P3b.

For each diagnostic region, BLAST bit scores were summed separately for gene1192- and gene1193-derived probes. A region was assigned to one paralog when the corresponding score was at least twice that of the alternative paralog. Regions that did not meet this threshold were classified as unresolved. Terminal regions truncated by read boundaries were classified as partial copies according to the diagnostic regions covered by the read.

The resulting assignments were used to reconstruct the sequence organization of individual tandem repeat units and identify units containing combinations of gene1192- and gene1193-derived sequences. Read architectures were normalized to a common orientation for visualization.

### Structural characterization of alternative TP alleles

Structural variation at gene1730/gene1731 and gene3232/gene3233 was characterized using Nanopore reads spanning each tandem locus. For each locus, 500-bp reference sequences immediately upstream of the first paralog and downstream of the second paralog were used as flanking anchors. Each anchor was aligned independently to locally extracted Nanopore reads using BLASTN. Alignments with at least 85% sequence identity and at least 300 bp aligned length were retained.

Reads containing qualifying alignments to both flanking anchors were classified as locus-spanning reads. For each read, the distance between the midpoints of the upstream and downstream anchor alignments was calculated to distinguish alternative structural alleles.

At the gene1730/gene1731 locus, distances of approximately 5.56 and 2.26 kb corresponded to intact tandem and deletion alleles, respectively. At the gene3232/gene3233 locus, distances of approximately 4.16 and 2.06 kb corresponded to intact tandem and contracted alleles, respectively.

These measurements represent distances between the midpoints of flanking sequence anchors rather than gene lengths or distances between gene boundaries. Structural allele distributions were compared among the ancestral and evolved genomic configurations and interpreted together with chromosome-scale LOH profiles.

### Overexpression of candidate TP genes

Candidate genes were overexpressed using the previously described pZF_EcoR1_TDH3 expression vector^11^. Gene1192 and gene1193 homologs in the SD108 v2.0 genome were identified by BLAST searches using the corresponding CBS573 gene sequences as queries against the JGI MycoCosm genome assembly. Candidate gene sequences were synthesized by Twist Bioscience (Table S2). Expression plasmids were constructed using NEBuilder HiFi DNA Assembly Master Mix (New England Biolabs). PCR-amplified DNA fragments (50–100 ng) and vector backbones were assembled and transformed into *Escherichia coli* DH5α. Plasmids recovered from individual colonies were verified by sequencing at Plasmidsaurus.

Verified expression plasmids were introduced into the SD108/ura3Δ strain using lithium acetate-mediated transformation, following previously described procedures^29^. Transformants were selected on synthetic complete medium lacking uracil (SC-URA), containing 5 g/L ammonium sulfate, 1.67 g/L yeast nitrogen base, 0.83 g/L synthetic complete amino acid supplement lacking uracil, 20 g/L glucose, and 20 g/L agar.

Transformants were cultivated in liquid SC-URA medium, washed three times with fresh SC-URA medium, and adjusted to OD600 = 1.0. Citramalate tolerance was assessed using a Bioscreen C Pro automated growth-analysis system. Each well of a 100-well Honeycomb microplate contained 20 µL of cell suspension and 180 µL of SC-URA medium supplemented with the indicated citramalate concentration. Cultures were incubated at 30 °C with continuous double-orbital shaking, and OD600 was recorded every 60 min for 125 or 145 h. Growth curves were generated from three technical replicates. The overexpression experiments included gene1192 and gene1193, together with their corresponding control strains.

### CRISPR/Cas9-mediated disruption of TP gene3232/gene3233

Loss-of-function mutants of TP loci were generated using a previously established CRISPR/Cas9 system for *P. kudriavzevii*^30^, with modifications to target conserved regions of tandem paralogs. Single-guide RNAs (sgRNAs) were designed to target conserved coding sequences within each TP set adjacent to a 3′ TGG protospacer-adjacent motif (Table S4). Candidate target sequences were screened against the SD108 genome using BLAST to evaluate potential off-target sites.

Donor DNA was designed with homology to sequences flanking the targeted region. Donors introduced a 14-bp deletion within the coding sequence, generating a frameshift, together with additional stop codons in multiple reading frames (TAGAATGAAATAA). Donor DNA was synthesized by Twist Bioscience and amplified by PCR (Table S4).

Cas9-sgRNA plasmids and donor DNAs were co-transformed into SD108 ura3Δ strain following established transformation procedures^31^. Edited colonies were screened by PCR using primers flanking the targeted region, and PCR amplicons were subjected to Nanopore sequencing to verify the intended deletions and stop codons.

Eight edited colonies were initially isolated for each targeted TP set, and three independently validated colonies were selected as biological replicates for subsequent phenotyping. The URA3 marker was restored by transformation with a PCR-amplified URA3 fragment using the Frozen-EZ Yeast Transformation II Kit (Zymo Research, catalog no. T2001).

### Statistical analysis

Statistical analyses were performed as described for individual experiments and figure legends.

For transcript-abundance comparisons between control and citramalate-treated conditions, Welch’s two-sample *t*-test was used as described in the corresponding supplementary figure legend.

For MAESTRO classification, model performance was assessed using held-out test predictions and confusion matrices from five-fold cross-validation. Feature-selection frequencies were calculated across repeated nested cross-validation runs.

Biological and technical replicate numbers, definitions of error bars, and statistical comparisons are specified in the corresponding figure legends.

## DATA AVAILABILITY

The sequencing data reported in this paper have been deposited in the National Center for Biotechnology Information (NCBI) under the umbrella BioProject accession number PRJNA1472702.

## CODE AVAILABILITY

The Binary MAESTRO source code and analysis scripts used in this study are available on GitHub at https://github.com/hsiehphCal2011/MAESTRO-binary.

## DISCLOSURE OF LARGE LANGUAGE MODEL USE

During manuscript preparation, ChatGPT (OpenAI), Gemini (Google), and Claude (Anthropic) were used to assist with language editing, text organization, and wording suggestions. All AI-assisted text was reviewed, revised, and approved by the authors.

## ACKNOWLEDGEMENTS

This work was funded by the DOE Center for Advanced Bioenergy and Bioproducts Innovation (U.S. Department of Energy, Office of Science, Biological and Environmental Research Program under Award Number DE-SC0018420 and DE-AC02-05CH1123). The work (proposal: 10.46936/10.25585/60001019) conducted by the US Department of Energy Joint Genome Institute (https://ror.org/04xm1d337), a DOE Office of Science User Facility, is supported by the Office of Science of the US Department of Energy operated under Contract No. DE-AC02-05CH11231. Any opinions, findings, and conclusions or recommendations are those of the author(s) and do not necessarily reflect the views of the U.S. Department of Energy.

## AUTHOR CONTRIBUTIONS

Y.Y., P.-H.H., H.Z., and S.L. conceived and designed the research. S.L. conducted the automated adaptive laboratory evolution (ALE) experiments and analyzed the evolutionary trajectories with P.-H.H. P.-H.H. performed genome-wide sequencing analyses, including variant identification, loss-of-heterozygosity and copy-number variation analyses, and long-read structural reconstruction of tandem-paralog loci. P.-H.H. developed and implemented the MAESTRO analysis framework and applied it to identify recurrent dosage-associated features during ALE. P.-H.H., J.L., and A.S. performed genetic perturbation experiments and phenotypic characterization of engineered strains. P.-H.H. and S.L. integrated the evolutionary, genomic, and phenotypic datasets. P.-H.H., S.L., H.Z., and Y.Y. interpreted the results and developed the genomic equalizer model framework. P.-H.H., S.L., J.L., A.S., H.Z., and Y.Y. contributed to manuscript preparation and figure development. Y.Y. and H.Z. supervised the research. All authors reviewed, edited, and approved the final manuscript.

## REFERENCES

1. Lee, S. Y. & Kim, H. U. Systems strategies for developing industrial microbial strains. Nat. Biotechnol. 33, 1061–1072 (2015).

2. Long, A., Liti, G., Luptak, A. & Tenaillon, O. Elucidating the molecular architecture of adaptation via evolve and resequence experiments. Nat. Rev. Genet. 16, 567–582 (2015).

3. Barrick, J. E. & Lenski, R. E. Genome dynamics during experimental evolution. Nat. Rev. Genet. 14, 827–839 (2013).

4. Li, Y., Petrov, D. A. & Sherlock, G. Single nucleotide mapping of trait space reveals Pareto fronts that constrain adaptation. Nat. Ecol. Evol. 3, 1539–1551 (2019).

5. Elena, S. F. & Lenski, R. E. Evolution experiments with microorganisms: the dynamics and genetic bases of adaptation. Nat. Rev. Genet. 4, 457–469 (2003).

6. Lang, G. I. et al. Pervasive genetic hitchhiking and clonal interference in forty evolving yeast populations. Nature 500, 571–574 (2013).

7. Tran, V. G. et al. An end-to-end pipeline for succinic acid production at an industrially relevant scale using Issatchenkia orientalis. Nat. Commun. 14, 6152 (2023).

8. Montaño López, J., Duran, L. & Avalos, J. L. Physiological limitations and opportunities in microbial metabolic engineering. Nat. Rev. Microbiol. 20, 35–48 (2022).

9. Alper, H. & Stephanopoulos, G. Engineering for biofuels: exploiting innate microbial capacity or importing biosynthetic potential? Nat. Rev. Microbiol. 7, 715–723 (2009).

10. Tran, V. G. et al. Decompartmentalization of the yeast mitochondrial metabolism to improve chemical production in Issatchenkia orientalis. Nat. Commun. 16, 7110 (2025).

11. Wu, Z.-Y. et al. Metabolic engineering of low-pH-tolerant non-model yeast, Issatchenkia orientalis, for production of citramalate. Metab Eng Commun 16, e00220 (2023).

12. Tan, S.-I. et al. High yield production of 3-hydroxypropionic acid using Issatchenkia orientalis. Nat. Commun. 17, 899 (2026).

13. Tan, L.-R. et al. Xylose metabolic engineering of Issatchenkia orientalis for 3-hydroxypropionic acid production from cellulosic hydrolysate without nutrient supplementation. Bioresour. Technol. 455, 134783 (2026).

14. Hsieh, P.-H., et al. MAESTRO uncovers tandem paralog dynamics as a core driver of fungal stress adaptation. bioRxiv (2025) doi:10.1101/2025.08.29.673034.

15. Harris, A. et al. Structure and efflux mechanism of the yeast pleiotropic drug resistance transporter Pdr5. Nat. Commun. 12, 5254 (2021).

16. Chen, P. & Zhang, J. The loci of environmental adaptation in a model eukaryote. Nat. Commun. 15, 5672 (2024).

17. Sharp, N. P., Sandell, L., James, C. G. & Otto, S. P. The genome-wide rate and spectrum of spontaneous mutations differ between haploid and diploid yeast. Proc. Natl. Acad. Sci. U. S. A. 115, E5046–E5055 (2018).

18. Douglass, A. P. et al. Population genomics shows no distinction between pathogenic Candida krusei and environmental Pichia kudriavzevii: One species, four names. PLoS Pathog. 14, e1007138 (2018).

19. Ruiz, A. & Ariño, J. Function and regulation of the Saccharomyces cerevisiae ENA sodium ATPase system. Eukaryot. Cell 6, 2175–2183 (2007).

20. Hoepfner, D. et al. An integrated approach for identification and target validation of antifungal compounds active against Erg11p. Antimicrob. Agents Chemother. 56, 4233– 4240 (2012).

21. Fawcett, J. A. & Innan, H. The role of gene conversion in preserving rearrangement hotspots in the human genome. Trends Genet. 29, 561–568 (2013).

22. Pongcharoen, P. The ability of Pichia kudriavzevii to tolerate multiple stresses makes it promising for developing improved bioethanol production processes. Lett. Appl. Microbiol. 75, 36–44 (2022).

23. Oberoi, H. S. et al. Ethanol production from alkali-treated rice straw via simultaneous saccharification and fermentation using newly isolated thermotolerant Pichia kudriavzevii HOP-1. J. Ind. Microbiol. Biotechnol. 39, 557–566 (2012).

24. Li, H. & Durbin, R. Fast and accurate short read alignment with Burrows-Wheeler transform. Bioinformatics 25, 1754–1760 (2009).

25. McKenna, A. et al. The Genome Analysis Toolkit: a MapReduce framework for analyzing next-generation DNA sequencing data. Genome Res. 20, 1297–1303 (2010).

26. Chen, T. & Guestrin, C. XGBoost. in Proceedings of the 22nd ACM SIGKDD International Conference on Knowledge Discovery and Data Mining 785–794 (ACM, New York, NY, USA, 2016).

27. Li, H. Minimap2: pairwise alignment for nucleotide sequences. Bioinformatics 34, 3094–3100 (2018).

28. Danecek, P. et al. Twelve years of SAMtools and BCFtools. Gigascience 10, giab008 (2021).

29. Lee, Y.-G. et al. Cas9-based metabolic engineering of Issatchenkia orientalis for enhanced utilization of cellulosic hydrolysates. J. Agric. Food Chem. 70, 12085–12094 (2022).

30. Tran, V. G., Cao, M., Fatma, Z., Song, X. & Zhao, H. Development of a CRISPR/Cas9-Based Tool for Gene Deletion in Issatchenkia orientalis. mSphere 4, (2019).

31. Lee, Y.-G. et al. Cas9-based metabolic engineering of Issatchenkia orientalis for enhanced utilization of cellulosic hydrolysates. J. Agric. Food Chem. 70, 12085–12094 (2022).

